# Simultaneous characterization of enzyme binding and activity on cellulose and polyethylene terephthalate thin films

**DOI:** 10.64898/2026.12.18.775069

**Authors:** Susanne Hansen Troøyen, Christina Kanter, Axel Aurelius Paulsen Brundell, Karine Haaland Teller, Kristina Naasen Hellesnes, Peter Fojan, Gaston Courtade

## Abstract

The rapid growth of the clothing industry has led to a significant environmental challenge, with millions of tons of textile waste generated annually. A major hurdle in textile recycling is the prevalence of blended fabrics, particularly cotton–PET blends, which are difficult to separate using traditional mechanical or chemical methods. Enzymatic degradation offers a promising, specific alternative for recycling these materials. In this study, we employed surface plasmon resonance spectroscopy to characterize the interactions between a cutinase from *Fusarium solani pisi* (FsC) and spin-coated thin films of cellulose, PET, and a cellulose/PET blend. SPR was used to monitor binding of an inactive mutant (FsC-S120A) and a commercial *endo*-cellulase, as well as enzymatic degradation by wild-type FsC and the cellulase in real time. Even though binding to all substrates was partially irreversible, FsC degraded PET in both pure and blended films without being slowed by the presence of cellulase, suggesting its potential for processing complex textile waste. These findings provide critical insights into the enzymatic recycling of blended textiles using model thin-film systems.

## 1 Introduction

The global textile industry generates about 92 million tons of waste each year, much of which ends up in landfills because recycling processes are inadequate [1–5]. The majority of this waste consists of synthetic fibers, such as polyethylene terephthalate (PET), and natural cellulosic fibers. While methods exist for recycling pure materials, the widespread use of fiber blends—most commonly cotton and polyester—presents a major technical challenge for efficient material recovery [6, 7]. Enzymatic recycling has emerged as a sustainable solution, leveraging biocatalyst specificity to selectively degrade a single polymer component within a blend [8].

Cutinases (EC 3.1.1.74), a class of *α*/*β*-hydrolases, have shown significant potential for enzymatic recycling of PET [9–13]. Specifically, the cutinase from *Fusarium solani pisi* (FsC) has been extensively studied for its ability to degrade PET and other polyester surfaces [14–16]. To effectively engineer enzymes for textile recycling, a deep understanding of their binding kinetics and catalytic activity on solid substrates is required. However, studying these interactions on bulk textiles is challenging due to the complexity and heterogeneity of the fibers.

Surface plasmon resonance (SPR) spectroscopy is a powerful tool for these studies, enabling real-time, label-free monitoring of protein adsorption and film degradation [17]. The technique relies on exciting surface plasmons at the interface between a thin metal film and a dielectric medium, creating an evanescent field that penetrates approximately 200 nm into the sample [18]. Consequently, SPR is highly sensitive to changes in the refractive index within this local environment, which directly correlates to the mass of the enzyme bound to the surface or the loss of mass as the substrate is degraded [19].

Unlike traditional spectrophotometric assays, which quantify the accumulation of soluble degradation products (such as terephthalic acid from PET or reducing sugars from cellulose) in the bulk supernatant, SPR specifically monitors the insoluble fraction remaining on the sensor surface. This distinction is critical because SPR uniquely measures interfacial erosion. This allows simultaneous characterization of enzyme binding kinetics and subsequent surface-confined degradation, offering a more comprehensive view of heterogeneous catalysis at the solid-liquid interface.

Herein, we characterized the binding and activity of FsC (UniProt: P00590) on spin-coated thin films of cellulose, PET, and their blends using SPR. To evaluate simultaneous enzymatic activity on blended thin films, we used the commercially available GH12 *endo*-1,4-*β*-D-glucanase from *Aspergillus niger* (UniProt: O74705; henceforth, cellulase). By assessing kinetic parameters and binding irreversibility, we provide a tool to evaluate the suitability of FsC for the enzymatic recycling of blended textiles and to identify potential bottlenecks in the degradation process.

## 2 Results and discussion

### 2.1 Thin film characterization

Thin films of cellulose, PET, and an equal blend of cellulose and PET were prepared by spin-coating trifluoroacetic acid (TFA) suspensions onto gold-coated SPR sensors. Polydiallyldimethylammonium chloride (PDADMAC) was applied to the sensors before spin-coating to promote adhesion [20–23]. TFA is a suitable solvent for preparing thin films of cellulose–PET blends since both cellulose and PET readily dissolve in TFA at room temperature [24, 25]. Some cellulose hydroxyl groups can be trifluoroacetylated in TFA [26]. In IR spectra, the trifluoroacetyl carbonyl absorption band at 1797 cm^−1^ disappeared from sensors left in ambient air for 2 days at room temperature (Fig. S1), consistent with previous reports showing that these groups are readily removed upon exposure to atmospheric moisture [27–29]. Because IR absorption bands of covalently attached functional groups in IR spectra can not be distinguished from contaminant signals [30], it is unclear whether the absorption bands observed in freshly prepared cellulose sensors arise from covalently attached trifluoroacetyl groups or from residual TFA that evaporates during drying in air.

The surface topography of the films varied among substrates (Fig. 1). AFM imaging of the cellulose film showed smooth areas alongside fibril structures and protruding crystals, with an average root mean square (RMS) roughness of 1.5 nm (Fig. 1A). The PET film was smoother, with an RMS roughness of 0.4 nm and only minor craters and bumps evenly distributed across the film (Fig. 1B). When cellulose and PET were mixed together in a 1:1 ratio (cellulose–PET), phase separation was observed (Fig. 1C). In some areas of the film, one phase formed a continuous base enclosing evenly distributed disc-like features of a thicker second phase. In other areas, the second phase merged into a network pattern. This type of phase separation has been observed for thin films of other cellulose-polymer mixtures [24, 31]. We identified the thicker phase as cellulose using fluorescence microscopy, by staining the film with the cellulose-specific fluorescent dye Calcofluor White (Fig. S2). We measured film thickness by scraping off parts of the films and measuring height profiles across the edge. All the films had an average thickness of 12–15 nm (Fig. 1D-E and Table 1), and the height difference between low-height PET phase and the thicker cellulose phase in the mixed cellulose–PET film was about 5–15 nm.

**TABLE 1.** Film thickness and thickness increase during swelling in buffer. Thickness from AFM images was determined by extracting height profiles across a scraped edge for three separate scans per substrate. The errors represent the standard deviation from 3×3 height profiles. Thickness from SPR was determined using Eq. S-1. [18] from the SPR response at 785 nm relative to a clean gold sensor, based on a glycerol calibration curve (Fig. S3). The errors represent the thickness range calculated by assuming an RI uncertainty of ± 0.02 RIU for cellulose and PET (see details in Supporting Information). Swelling is shown as the thickness increase during incubation in buffer for 2–30 h until a stable SPR baseline was established (Fig. S3).

| **Coating** | **AFM (nm)** | **SPR (nm)** | **Swelling (%)** |
|---|---|---|---|
| Cellulose | 15 ± 2 | 14 ± 2 | 8.2 |
| PET | 12 ± 2 | 11 ± 1 | 0.2 |
| Cellulose–PET | 13 ± 5 | 12 ± 3 | 9.5 |

**FIGURE 1.**
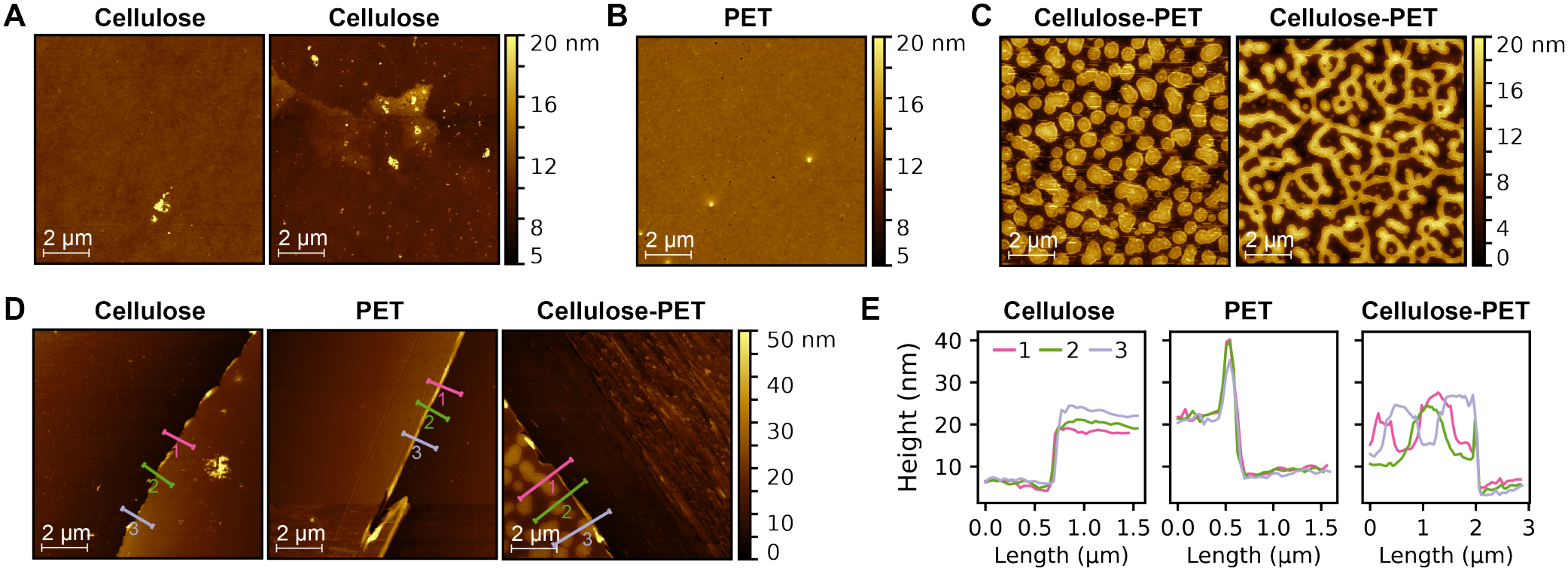
AFM images (10 × 10 µm) of cellulose (A), PET (B), and cellulose–PET (C) films coated on Si wafers. For cellulose and cellulose–PET, two images are shown to illustrate the topography variation in different areas. The root mean square (RMS) roughness of the films was 1.5 ± 0.6 nm (cellulose), 0.4 ± 0.1 nm (PET), and 4.4 ± 0.9 nm (cellulose–PET), based on 2–4 AFM scans of different areas across the films. Film thickness was determined by scraping off parts of the films (D) and extracting height profiles (E) across the resulting edge, for three separate scans per substrate. One representative image from each film is shown in D-E.

We also estimated film thickness by SPR using Eq. S-1 [18], which relates layer thickness to refractive index (RI), as described previously by Csarman *et al*. [20]. Using RIs reported for cellulose [32] and PET [33] at ~785 nm, we estimated film thicknesses of 11–14 nm for all films (see Table 1), matching the thickness determined by AFM.

Cellulose-containing thin films absorbed water during incubation in buffer, leading to about an 8–10% thickness increase (Table 1). To ensure a stable SPR baseline, we therefore equilibrated cellulose-coated SPR sensors in buffer for at least 24 h before injecting protein or enzyme samples (Fig. S3). The PET film did not swell after 2 h of incubation in buffer. The thin films serve as convenient model substrates for the study of enzymatic degradation of mixed cotton–PET textiles.

### 2.2 Equilibrium adsorption to substrate surfaces

We envisioned that enzymatic recycling of textile blends would involve enzymatic cocktails with mixed activities, including cellulases and cutinases/PET hydrolases. To optimize such an enzymatic cocktail for a substrate blend, the substrate-binding characteristics of individual enzymes must be considered, since overly strong or weak binding may hamper enzymatic activity [20, 34–36]. To address this, we used SPR to assess the equilibrium adsorption properties and binding kinetics of the inactive FsC-S120A variant on pre-swollen thin films of cellulose, PET, and the cellulose–PET blend.

We injected FsC-S120A onto the substrates at different concentrations, yielding sensorgrams showing adsorption and desorption kinetics for each protein concentration (Fig. S4). We then fitted a Langmuir adsorption isotherm to the maximum steady-state SPR responses for each protein injection and to the bulk protein concentrations. This analysis (Fig. 2) showed a weaker binding affinity for the PET thin films (900 nM) than is typical for cutinases binding to PET powder (10–100 nM) [35, 37, 38], and much weaker binding to the cellulose substrate. When interacting with the cellulose–PET blend thin film, FsC-S120A exhibited a binding affinity (720 nM) similar to that on PET, although the maximum binding response (*R*_max_) was 2-fold lower than on PET. The reduced *R*_max_ for the blended film indicates that fewer binding sites are available on the composite surface, consistent with the half-concentration of PET in the blend, yet FsC-S120A binds to the remaining sites just as tightly as on the pure PET film. This further suggests that the binding characteristics of the pure substrate films are preserved in the mixed-film phases.

**FIGURE 2.**
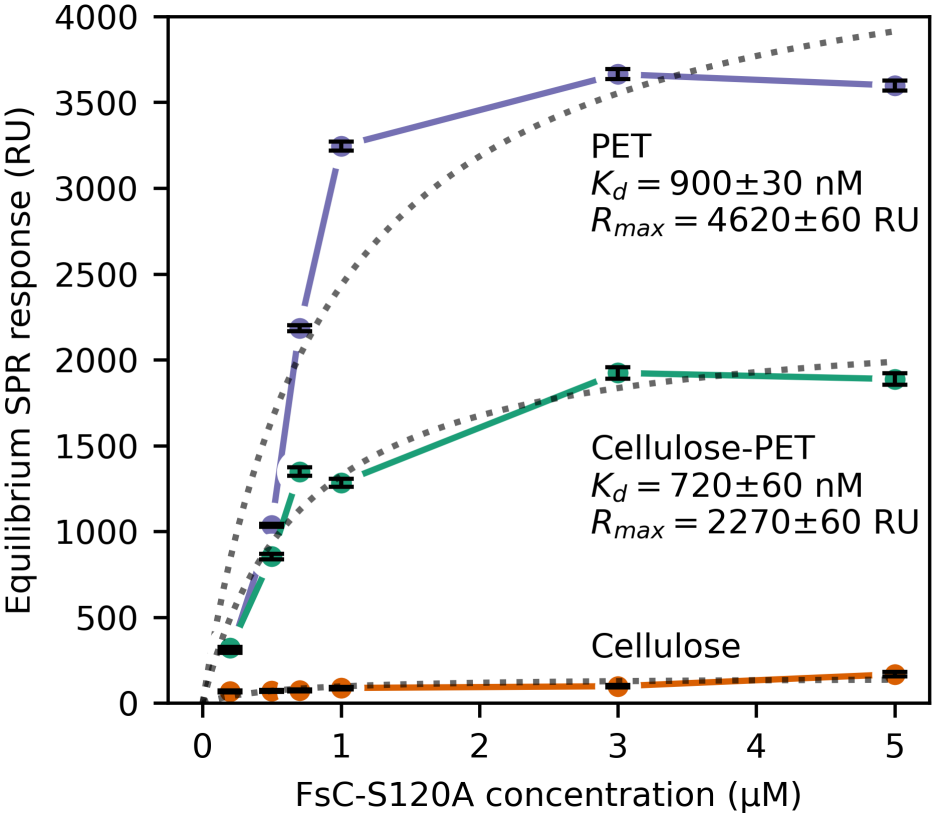
Langmuir adsorption isotherms of FsC-S120A binding to thin films of PET, cellulose, and a cellulose–PET blend, shown as the SPR response (785 nm) at equilibrium for free FsC-S120A concentrations of 0-5 µM. The error bars correspond to the standard deviation of the baseline resonance angles for each injection. The plot shows fitted apparent dissociation constants (*K*_*d*_) and maximum SPR responses (*R*_max_). On cellulose, the equilibrium SPR response did not reach saturation within the tested concentration range, and the binding parameters could not be reliably fit. The maximum SPR response at 5 µM was approximately 150 RU for cellulose and 3650 RU for PET.

As a control, we injected FsC-S120A on a PDADMAC-coated gold sensor (Fig. S4). We observed partially irreversible binding, indicating interaction with either gold or the PDADMAC coating. The SPR response at 5 µM was significantly higher than that observed on cellulose. Thus, we speculated that the weak binding to cellulose could arise from interactions with exposed PDADMAC or gold patches rather than direct interactions with cellulose. To confirm binding to both substrates, we assessed FsC binding to the cellulose and PET powders used to prepare the TFA suspensions through spectrophotometric pull-down assays (Fig. S5). Here, FsC-S120A showed clear binding to the cellulose powder (*K*_*d*_ = 0.7 µM) and only slightly stronger binding to PET (*K*_*d*_ = 0.4 µM), with similar binding capacity (*B*_max_) per gram of substrate. The much weaker binding of FsC-S120A to the cellulose thin film suggests that cellulose undergoes substantial structural changes during film production, while PET binding properties are less affected. The decreased affinity for cellulose in the thin film may be related to decreased crystallinity upon suspension in TFA [39–41].

### 2.3 Association and dissociation kinetics

Unlike typical SPR data for reversible association processes, where the signal returns to baseline after dissociation, our sensorgrams plateaued well above baseline during wash-off (Fig. S4). This indicates that during the timescale of our experiments, a significant fraction of the protein remains bound to the surface. Because the Langmuir model assumes a completely reversible adsorption process, the determined *K*_*d*_ values (Fig. 2) are apparent equilibrium constants that do not accurately describe the dynamics of our system [42]. Therefore, we analyzed the sensorgrams by fitting four possible models [43] to the data (Fig. 3), comprising fully reversible binding (M1), reversible binding with a transition to irreversible binding (M2) [44, 45], parallel reversible and irreversible binding (M3), and fully irreversible binding (M4). We also included the binding of cellulase from *A. niger* to PET, which likewise showed irreversible binding (Fig. 3). M1 and M4 are included for illustrative purposes, though all protein-substrate combinations show both reversible and irreversible adsorption, yielding poor fits for these models. Kinetic data for FsC-S120A binding to the PDADMAC-coated gold sensor are provided in Fig. S6.

**FIGURE 3.**
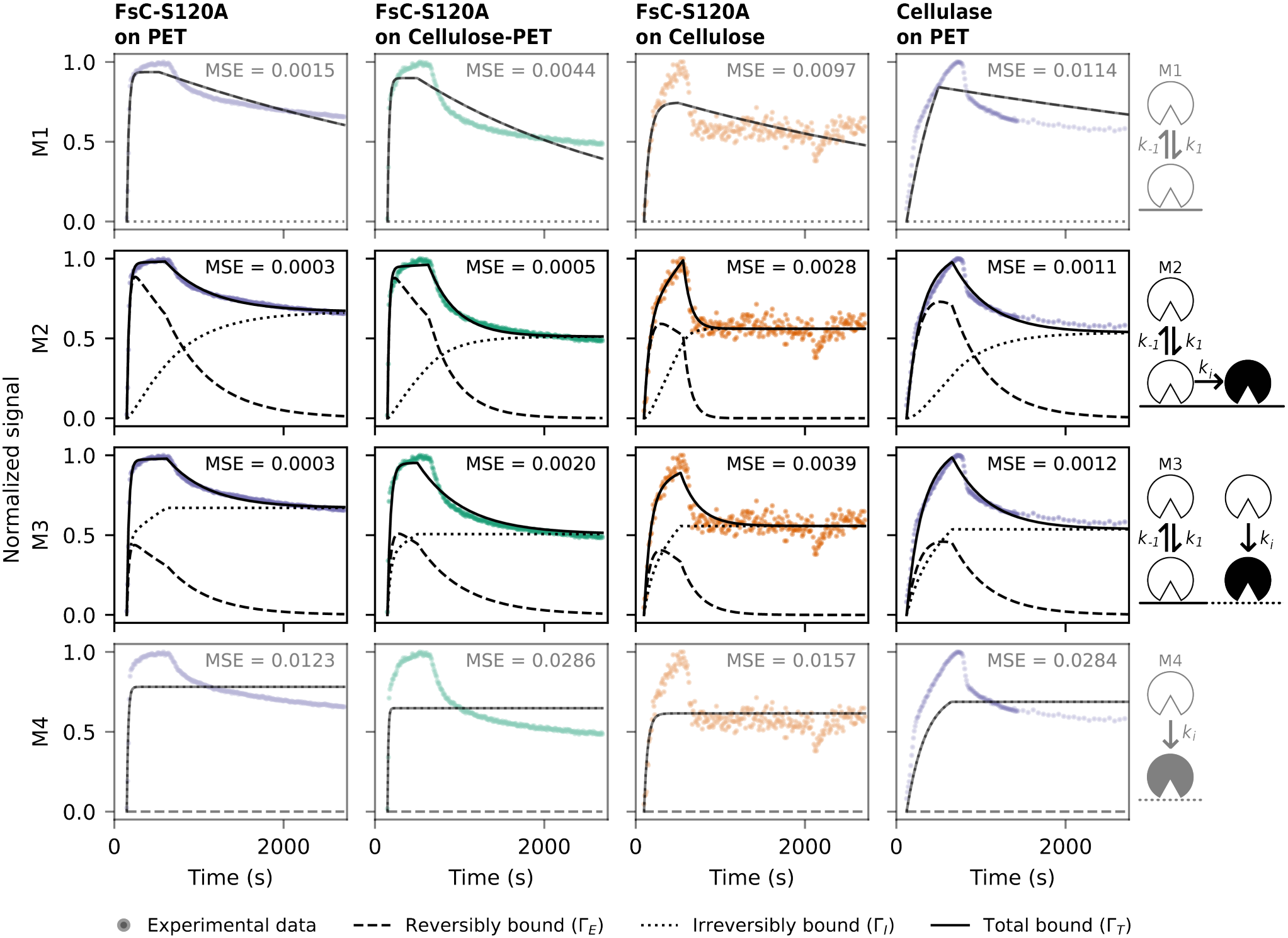
Kinetic models fit to SPR sensorgrams (colored dots) for the inactive variant FsC-S120A (5 µM) binding to PET, cellulose–PET, and cellulose thin films (Fig. S4), and for cellulase (15 µM) binding to PET. The models include fully reversible binding (M1; first row), reversible binding with a transition to irreversible binding (M2; second row), parallel reversible and irreversible binding (M3; third row), and fully irreversible binding (M4; fourth row). In the model illustrations (right), white protein symbols indicate free and reversibly bound protein, and black symbols indicate irreversibly bound protein. Reversible and irreversible binding sites are shown as solid and dotted lines, respectively. The symbols indicate the rate constants for association (*k*_1_), dissociation (*k*_−1_) and transition to the irreversibly bound state (*k*_*i*_). The fits for the reversibly bound (dashed line), irreversibly bound (dotted line), and total bound protein (solid line) are shown on the plots. Each plot shows the mean squared error (MSE) to indicate the model’s deviation from the experimental data.

While both M2 (Table 2) and M3 (Table 3) provide similarly good statistical fits to the data, each requires unique assumptions and interpretations. In M3, the protein partitions into two distinct populations: a reversible fraction (*k*_1_/*k*_−1_) and an irreversible fraction (*k*_*i*_). For PET, the reversible association (*k*_1_ ≈ 3542 M^−1^s^−1^ for FsC-S120A and *k*_1_ ≈ 178 M^−1^s^−1^ for cellulase) and the irreversible association (*k*_*i*_ ≈ 3671 M^−1^s^−1^ for FsC-S120A and *k*_*i*_ ≈ 105 M^−1^s^−1^ for cellulase) proceed at similar rates, suggesting that the fraction each protein ends up in is determined at the moment of contact. This indicates kinetic partitioning at the surface, where the local topography of the PET film determines the stability of the enzyme-substrate complex. The interpretation of M3 aligns directly with the mechanism proposed by Thomsen *et al*. [46], in which enzymes can bind unproductively across the entire PET surface. This unproductive binding can be caused by specific motifs, such as highly crystalline regions in the PET film, which trap the protein.

**TABLE 2.**
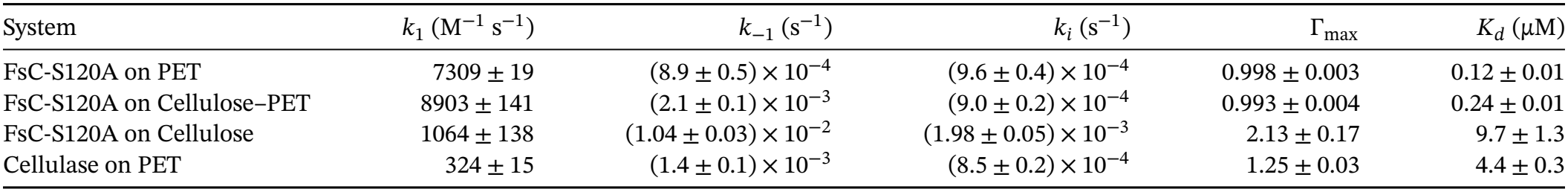
Fitted kinetic parameters for model M2: rate constants for association (*k*_1_), dissociation (*k*_−1_), and transition to the irreversibly bound state (*k*_*i*_), maximum surface coverage (Γ_max_, based on the normalized SPR response), and dissociation constants for the reversible fraction (*K*_*d*_).

| System | *k*<sub>1</sub> (M<sup>−1</sup> s<sup>−1</sup>) | *k*<sub>−1</sub> (s<sup>−1</sup>) | *k<sub>i</sub>* (s<sup>−1</sup>) | Γ<sub>max</sub> | *K<sub>d</sub>* (µM) |
|---|---|---|---|---|---|
| FsC-S120A on PET | 7309 ± 19 | (8.9 ± 0.5) × 10<sup>−4</sup> | (9.6 ± 0.4) × 10<sup>−4</sup> | 0.998 ± 0.003 | 0.12 ± 0.01 |
| FsC-S120A on Cellulose–PET | 8903 ± 141 | (2.1 ± 0.1) × 10<sup>−3</sup> | (9.0 ± 0.2) × 10<sup>−4</sup> | 0.993 ± 0.004 | 0.24 ± 0.01 |
| FsC-S120A on Cellulose | 1064 ± 138 | (1.04 ± 0.03) × 10<sup>−2</sup> | (1.98 ± 0.05) × 10<sup>−3</sup> | 2.13 ± 0.17 | 9.7 ± 1.3 |
| Cellulase on PET | 324 ± 15 | (1.4 ± 0.1) × 10<sup>−3</sup> | (8.5 ± 0.2) × 10<sup>−4</sup> | 1.25 ± 0.03 | 4.4 ± 0.3 |

**TABLE 3.**
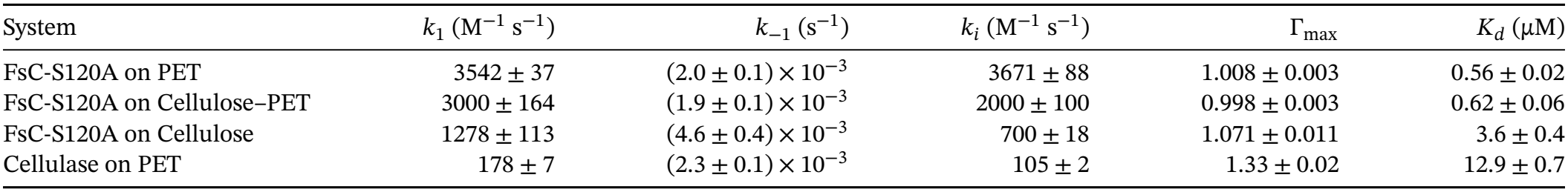
Fitted kinetic parameters for model M3: rate constants for association (*k*_1_), dissociation (*k*_−1_), and irreversible association (*k*_*i*_), maximum surface coverage (Γ_max_, based on the normalized SPR response), and dissociation constants for the reversible fraction (*K*_*d*_).

| System | *k*<sub>1</sub> (M<sup>−1</sup> s<sup>−1</sup>) | *k*<sub>−1</sub> (s<sup>−1</sup>) | *k*<sub>*i*</sub> (M<sup>−1</sup> s<sup>−1</sup>) | Γ<sub>max</sub> | *K*<sub>*d*</sub> (µM) |
|---|---|---|---|---|---|
| FsC-S120A on PET | 3542 ± 37 | (2.0 ± 0.1) × 10<sup>−3</sup> | 3671 ± 88 | 1.008 ± 0.003 | 0.56 ± 0.02 |
| FsC-S120A on Cellulose–PET | 3000 ± 164 | (1.9 ± 0.1) × 10<sup>−3</sup> | 2000 ± 100 | 0.998 ± 0.003 | 0.62 ± 0.06 |
| FsC-S120A on Cellulose | 1278 ± 113 | (4.6 ± 0.4) × 10<sup>−3</sup> | 700 ± 18 | 1.071 ± 0.011 | 3.6 ± 0.4 |
| Cellulase on PET | 178 ± 7 | (2.3 ± 0.1) × 10<sup>−3</sup> | 105 ± 2 | 1.33 ± 0.02 | 12.9 ± 0.7 |

In contrast to this heterogeneous view of the surface, M2 considers all binding sites as equal and suggests that a post-binding conformational change produces the irreversibly bound state. Such a conformational change may relate to protein spreading on the substrate surface, exposing its hydrophobic core to maximize favorable interactions with the hydrophobic PET surface [47, 48]. According to this model, association to PET occurs with about 2-fold higher on-rates than those obtained from M3. Interestingly, the association step is followed by comparably fast transitions to either unbound (*k*_−1_ ≈ 0.00089 s^−1^ for FsC-S120A and *k*_−1_ ≈ 0.0014 s^−1^ for cellulase) or irreversibly bound states (*k*_*i*_ ≈ 0.00096 s^−1^ for FsC-S120A and *k*_*i*_ ≈ 0.00085 s^−1^ for cellulase). The similar timescales of dissociation and the irreversible transition imply that the fate of each binding event—dissociation or irreversible transition—is decided within minutes of association to PET.

Conformational changes in FsC binding to hydrophobic poly(methyl methacrylate) particles have been shown to occur instantaneously upon surface contact [49], consistent with our PET data. However, on our cellulose data, both models capture a slow transition to the irreversibly bound state. According to M3 (Table 3), the irreversible association of FsC-S120A (*k*_*i*_ ≈ 700 M^−1^s^−1^) to cellulose is about 2-fold slower than the reversible association (*k*_1_ ≈ 1278 M^−1^s^−1^). Slower irreversible association is consistent with the conformational changes needed to produce the irreversibly bound state [50]. This is also apparent in the kinetic data obtained from M2 (Table 2), where the transition to irreversibly bound (*k*_*i*_ ≈ 0.002 s^−1^) is 5-fold slower than dissociation (*k*_−1_ ≈ 0.01 s^−1^) for the cutinase. M2 has been used to describe binding of Cel7A and Cel7B from *T. longibrachiatum* to cellulose thin films [45], yielding a similar trend where the irreversible transition was about an order of magnitude slower than dissociation.

To interpret these results, we emphasize that the choices made during experiment design and analysis affect the outcomes. The reversibility of a process depends on the observation window we chose; as such, we cannot rule out the possibility that proteins that appear irreversibly bound on the timescale of our experiments would dissociate very slowly if the data were recorded for longer. Moreover, our choice of kinetic models describes ideal processes. In M3, reversible and irreversible binding are differentiated by two binding site types (one that allows dissociation and one that does not), whereas in M2, this differentiation is based on the protein’s tendency to adopt an irreversibly bound conformation. In reality, heterogeneous insoluble substrates like cellulose and PET may contain more than one or two binding site types to which proteins may adsorb with a range of affinities [51]. Similarly, the bound population can adopt a range of conformational states where dissociation is either allowed or restricted [44]. The extent to which a kinetic model captures a conformational change depends on how quickly it occurs, because very fast conformational changes are not rate-limiting in the overall kinetics. Both models therefore support a greater tendency for FsC-S120A to become irreversibly bound to PET than to cellulose. This can be rationalized by the fact that PET is more hydrophobic than cellulose, and protein spreading is faster on hydrophobic surfaces, where hydrophobic interactions dominate and hydrogen bonding does not slow spreading [47, 48, 52]. Although the irreversible transition on cellulose (*k*_*i*_ ≈ 0.002 s^−1^) is on the same order of magnitude as on PET (*k*_*i*_ ≈ 0.001 s^−1^), the overall kinetics of irreversible association are much slower on cellulose because of its 20-fold slower association. We interpret this slow association as a conformational rearrangement where the weakly bound protein eventually reaches an irreversibly bound conformation on cellulose.

The AFM images (Fig. S7) showed that the PET phase occupied about 46–47% of the total two-dimensional area in the mixed film. Because the PET phase has an 11-fold higher FsC-S120A binding site density (Eq. S-2), it accounts for about 90% of the total binding sites in the mixed film. Therefore, the kinetic parameters of FsC-S120A on the mixed film were similar to those on PET (Tables 2 and 3). However, because these models do not account for different binding kinetics in each phase, the fitted parameters are composite rate constants that describe the overall kinetics of the system [36].

### 2.4 Irreversible surface occupancy and surfactant disruption

For enzyme cocktails to effectively depolymerize composite cellulose–PET substrates, the enzymes must not block each other’s access to their respective substrates. Irreversible binding of cellulase to PET and cutinase to cellulose is therefore not desirable. Regardless of whether irreversibility stems from substrate topography (M3) or the proteins’ own susceptibility to spreading (M2), the fast kinetics of FsC interactions with PET give it an advantage over the slower cellulase. As shown in Fig. 4, FsC-S120A displayed an irreversible surface occupancy (Γ_*I*_ /Γ_max_) of 66% after complete saturation of the PET surface. Under M3 kinetics, 66% of the available surface sites bind the cutinase irreversibly. In contrast, irreversible surface occupancy by cellulase on PET was around 40% within the same incubation time. Cellulase did not reach complete saturation, so this fraction does not directly compare with the 66% for FsC-S120A. The rate constants instead show that FsC-S120A associates with PET sites more than an order of magnitude faster than cellulase (Tables 2 and 3), despite the 3-fold lower concentration injected. We therefore predicted that FsC would be largely unaffected by cellulase, as the degradation experiments later confirmed (Fig. 5).

**FIGURE 4.**
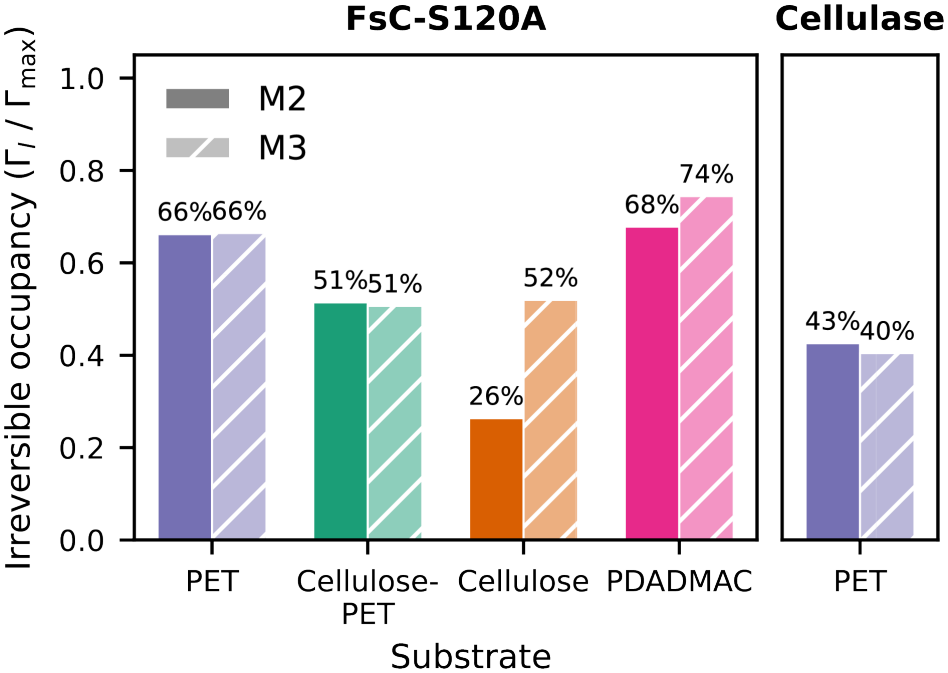
Irreversible surface occupancy on PET, cellulose–PET and cellulose thin films, and the PDADMAC control, defined as the ratio of the model-fitted irreversibly bound surface coverage (Γ_*I*_) at the end of rinsing with buffer to the fitted maximum surface coverage (Γ_max_), i.e., the total number of binding sites at saturation, based on binding models M2 and M3 (Figs. 3 and S6).

**FIGURE 5.**
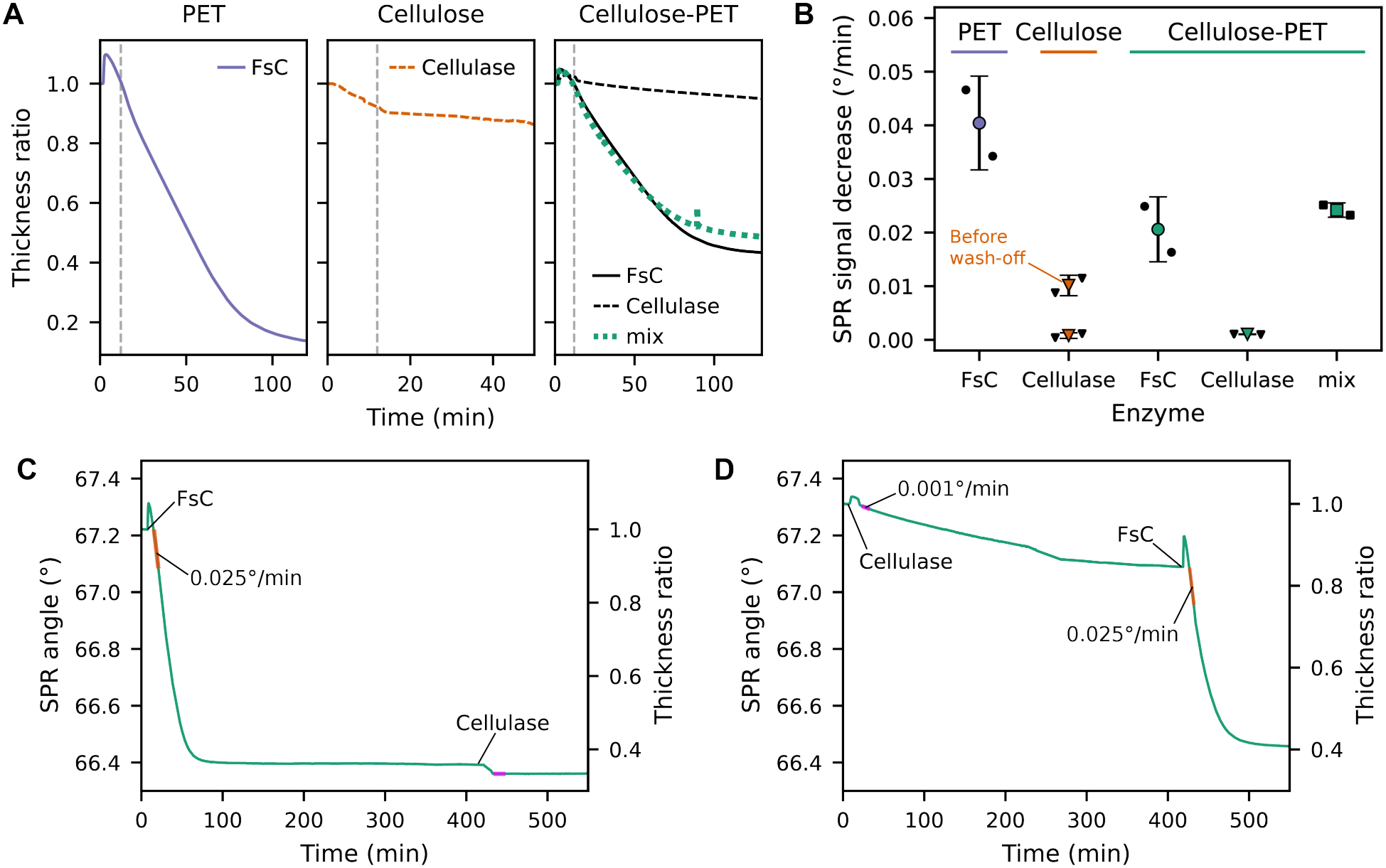
Enzymatic degradation of thin films by FsC and cellulase. (A) SPR sensorgrams (785 nm) of FsC and cellulase (15 µM) injected on PET, cellulose, and cellulose–PET thin films. The enzyme was injected for 10 min (gray line), after which the sensor was washed with buffer. (B) Rate of SPR signal decrease (see Fig. S9) measured after injection of FsC (circles), cellulase (triangles), or an equimolar mixture of FsC and cellulase (squares) on PET, cellulose, and cellulose–PET thin films from two parallel experiments (black markers). The error bars represent the standard deviation between the two parallels. For cellulose, the rates before and after wash-off (gray line in A) are shown as indicated on the plot. (C-D) SPR sensorgrams (785 nm) from sequential injection of FsC followed by cellulase (C), and cellulase followed by FsC (D) on the cellulose–PET thin film. Injection start points are indicated on the plots. The rates were determined as the slope of a regression line (red and pink lines for FsC and cellulase, respectively) fitted to a 5-minute region of the measured SPR response after binding.

We observed high irreversible surface occupancy of FsC-S120A on the polycationic PDADMAC layer (Fig. 4), indicating that irreversible binding is not solely driven by hydrophobic interactions. Here, strong electrostatic interactions may instead dominate. Previous studies have shown that adding a surfactant such as cetyltrimethylammonium bromide weakens interactions between cutinases and PET [35]. We therefore tested the effect of another surfactant, sodium dodecyl sulfate (SDS), on binding irreversibility. On PET and cellulose–PET, SDS effectively removed residual mass from the surfaces, regenerating the SPR baseline profiles observed prior to injection of both FsC-S120A and cellulase (Fig. S8). In contrast, SDS could not remove FsC-S120A irreversibly bound to the cellulose- and PDADMAC-coated surfaces. The observation that PET binding can be physically disrupted, whereas cellulose binding remains, at least at the SDS concentration tested here, supports the idea that irreversible cellulose interactions involve strong polar interactions and more extensive spreading on the cellulose surface, as indicated by the slower irreversible transition. This aligns with observations by van der Veen *et al*. on lysozyme and *α*-lactalbumin interactions with silica surfaces, showing that protein spreading on hydrophilic surfaces is slower and more extensive than on hydrophobic ones [47].

### 2.5 Enzymatic degradation of thin films

We next examined the enzymatic degradation of PET, cellulose, and cellulose–PET thin films using the active wild-type FsC and cellulase (Figs. 5 and S9). After 10 min of enzyme injection, the sensors were rinsed with buffer until the SPR signal was stabilized. After this, we inspected the SPR sensors by SEM (Fig. S10). Interestingly, FsC almost completely removed the PET film within two hours after the injection (Fig. 5A). The cutinase remained active on the PET surface, and the film thickness decreased at a constant rate, despite washing off all free enzyme. Cutinases prefer amorphous regions of PET [53], which can lead to the formation of porous structures during degradation [54–56].

SEM of the degraded PET sensor showed pits in the FsC-treated region (Fig. S10A), as did AFM of an FsC-treated PET film (Fig. S11). This suggests that FsC can form cavities that shield enzymes from buffer flow during wash-off. This hole-digging mechanism aligns with that proposed by Thomsen *et al*. for the cutinase PHL7, where negatively charged residues on the enzyme surface repel the negative charges on hydrolyzed PET chains, forcing the enzyme to progress downward rather than move laterally across the film [46]. Like PHL7, FsC displays a negative surface electrostatic potential away from the active site (Fig. S12), supporting a similar mode of action.

The initial enzymatic degradation of the cellulose film by cellulase was 4-fold slower than that of cutinase on PET (Fig. 5B). The rates are displayed as the negative slopes of the SPR sensorgrams (Fig. S9). At the end of injection, degradation slowed significantly, indicating that most of the active enzyme was washed off (Fig. 5A and B). Ma *et al*. showed that irreversible binding to cellulose negatively impacted cellulase activity [57]. In our results, the slow decrease in film thickness during buffer rinse shows that some activity remained, indicating that irreversibly bound cellulase may still be catalytically active. However, heterogeneous surface structures (see SEM images in Fig. S10B) may also physically restrict cellulase wash-off, mimicking irreversible binding in our SPR measurements. A similar effect can result from cracks formed by selective hydrolysis of more amorphous regions [58, 59]. Indeed, we observed substantial cellulose degradation in more heterogeneous regions of the film, where exposed crystals were found in the cellulase-treated areas. Homogeneous regions were smoother in treated areas, supporting the idea that the *endo*-acting cellulase shaved off highly accessible surface features [60].

On the mixed cellulose–PET film, we observed independent activities of the cutinase and cellulase. The degradation rates were halved compared to those for the pure substrates (Fig. 5B), as expected when each phase covers about half of the film and thus presents about half of the binding sites. Because cellulase activity is low, FsC dominates degradation of the mixed substrate, and the sensorgrams after mixed injection differ little from those after FsC alone. This contrasts with Kaabel *et al*., who found that cutinase from *Humicola insolens* (HiC) was the limiting component in degrading mixed cotton–PET textiles when combined with a commercial cellulase blend [13]. As with the PET film, FsC activity on the mixed substrate continued after buffer rinse until the baseline stabilized at about half the original thickness. This indicates that FsC degraded the PET phase in both the presence and absence of cellulase. SEM images of the cellulose–PET film (Fig. S10C) indicated that simultaneous treatment with the enzyme mixture produced a more heterogeneous surface compared to when the enzymes were injected individually. Because most degradation occurs without a continuous supply of free enzyme, cutinase activity is confined to the PET patches occupied at wash-off. The cellulose network may keep FsC from reaching neighboring patches unless local cellulase activity disrupts it. However, because of the overall heterogeneity of the film (Figs. 1 and S2) and the similar thickness decrease in the presence and absence of cellulase, it is difficult to conclude that the enzymes cooperate in this way.

To address possible synergistic or blocking effects between FsC and cellulase, we recorded SPR sensorgrams where each enzyme was injected sequentially onto the cellulose–PET substrate (Fig. 5C and D). Irrespective of injection order, the film was degraded to about 40% of its initial thickness, mostly due to FsC activity. When the cutinase was injected first, subsequent activity by the cellulase only proceeded during the injection time (Fig. 5C), indicating that irreversibly bound FsC (Fig. 4) may block its access to productive sites on cellulose. When the cellulase was injected first (Fig. 5D), residual cellulase activity during wash-off led to slow degradation of the cellulose phase over several hours. Subsequent degradation by FsC led to the same rate of thickness decrease as observed for FsC on the fresh cellulose–PET film. These observations indicate that FsC activity is not significantly hindered by cellulase because of its fast binding kinetics, whereas cellulase may be blocked by irreversibly bound FsC. This aligns with the results of Kaabel *et al*., where cellulose degradation was less effective in the presence of cutinase [13].

## 3 Conclusions

Using two kinetic models that incorporated both reversible and irreversible binding (M2 and M3), we showed that FsC-S120A binding to PET involved fast association and a rapid transition to the irreversibly bound state. In contrast, we observed lower affinity and slower irreversible binding on cellulose. We attributed these kinetic differences to substrate hydrophobicity, with the more hydrophobic PET surface promoting faster binding and stronger hydrophobic interactions. We confirmed that adding a surfactant removed irreversibly bound protein from the PET surface, suggesting that hydrophobic interactions drive irreversible PET binding.

Because both FsC and cellulase remain active hours after a buffer rinse, irreversible binding may not equal non-productive binding. However, a cutinase in a cavity dug into the PET film can dissociate and rebind locally, avoiding wash-off, as the pits observed by SEM and AFM indicate. Similarly, given the swelling observed in the cellulose film, the cellulase may become temporarily trapped in heterogeneous cellulose regions, preventing wash-off before re-association.

In our SPR experiments, FsC activity strongly dominated on the cellulose–PET film. While FsC appears to be an excellent candidate for hydrolysis of the PET component, using a single *endo*-cellulase for the cellulose component is not sufficient in a potential textile-recycling process. Still, our results provide an example of the simultaneous action of enzyme mixtures on mixed cellulose–PET substrates. Future research should assess irreversible binding as a potential inhibition of efficient enzymatic textile recycling.

## Acknowledgments

G.C. gratefully acknowledges funding from the Novo Nordisk Foundation (grant number NNF22OC0073963). The Research Council of Norway is acknowledged for support to the Norwegian Micro- and Nano-Fabrication Facility, NorFab (project number 349807). We are grateful to Assoc. Prof. Jeppe Kari from Roskilde University for inspiring and helpful discussions, and to Assoc. Prof. Catherine Taylor Nordgård from the Norwegian University of Science and Technology for her insights on fluorescence microscopy imaging of our thin films.

## Conflicts of interest

The authors declare no conflicts of interest.

## Data availability and supporting information

Experimental procedures and supplementary figures are available in the supplementary information of this article (references cited in the supplementary information: [16, 18, 20, 23, 28, 32, 33, 61–69]). Data and code used to fit kinetic models and generate figures are available at https://github.com/gcourtade/papers/tree/master/2026/SPR.

## Notes

https://github.com/gcourtade/papers/tree/master/2026/SPR

### Competing Interest Statement

The authors have declared no competing interest.

