## supplementary for "Simultaneous characterization of enzyme binding and activity on cellulose and polyethylene terephthalate thin films"

*Corresponding author: gaston.courtade@ntnu.no

### MATERIALS AND METHODS

#### Chemicals

Crystalline PET powder ($38 \pm 3\%$ crystallinity [1]) was purchased from GoodFellow (product code: ES306031). Cellulose powder (Avicel PH-101, product code: 11363) and polydiallyldimethylammonium chloride (PDADMAC, product code: 522376) were purchased from Sigma-Aldrich. Cellulase (*endo*-1,4-$\beta$-D-glucanase from *Aspergillus niger*, UniProt: O74705) was purchased from Megazyme (product code: E-CELAN).

#### Preparation of thin films

SPR sensor slides ($1.2 \times 2.0$ $cm^2$) of glass coated with a $\sim$ 3 nm chromium adhesion layer and a $\sim$ 50 nm gold layer were purchased from BioNavis (Finland). The slides were cleaned for 4 min at 40°C using a PSD PRO-UV T6 UV Ozone Cleaner (Novascan, USA), and rinsed under a stream of nitrogen. The gold surface was covered with a 100 mg $L^{-1}$ solution of PDADMAC in 10 mM NaCl, and left for 30 min before rinsing with ultrapure Milli-Q water. The slides were dried for 1 h at 80°C. PET and cellulose powder (3%, w/v) were dissolved separately in trifluoroacetic acid (TFA, Sigma-Aldrich) by stirring at room temperature for 4–5 days. These solutions were diluted with TFA to produce 0.25% PET, 0.25% cellulose, and a blend of 0.125% PET and 0.125% cellulose. Thin films were deposited on the SPR slides by spin-coating a 100 μL solution volume for 60 s at 4000 rpm, with 3000 rpm $s^{-1}$ acceleration [2], using a WS-400B-6NPP-LITE spin coater (Laurell Technologies, USA). The films were then dried for 1 h at 60°C.

#### FT-IR spectroscopy

FT-IR spectra were recorded on an Alpha FTIR spectrometer (Bruker) in ATR mode on SPR sensors coated with thin films made from cellulose and PET solutions (0.5–1%, w/w) in TFA. For cellulose, FT-IR spectra were recorded before and after drying the film in air for 2 days after depositing the film.

#### Atomic force microscopy (AFM)

AFM images of thin films coated on Si wafers (using the same protocol as for the SPR slides) were captured using a Dimension Icon AFM (Bruker, USA) equipped with a ScanAsyst-Air probe (Bruker) with a silicon nitride cantilever (70 kHz, 0.4 N/m). Areas of 10 × 10 μm were imaged with a scan rate of 0.501 Hz, at a resolution of 256 samples per line. To determine film thickness, parts of the films were scraped off with a scalpel, and the edges were scanned at three separate areas. Images were processed and analyzed in Gwyddion [3]. Processing consisted of data leveling by mean plane subtraction and row alignment. The root mean square (RMS) roughness was calculated based on 2–4 scans across each film. Film thickness was calculated as the average height difference of 3 height profiles across the scraped edges from 3 separate scans.

#### Fluorescence microscopy

To distinguish cellulose and PET phases in the cellulose-PET film, we stained the film with cellulose-specific Calcofluor White Stain (Sigma-Aldrich, product code: 18909). To confirm that the PET phase would not be stained, we used the same procedure on a pure PET film. The stain solution was dripped onto the films and left for 10 min. The substrates were then rinsed in MQ water and dried under a stream of pressurized air. Fluorescence microscopy images were captured with a Zeiss AxioObserver microscope at 20× magnification using a 0.8 NA lens, with a 49 filter cube with excitation at 365 nm and emission at 420–470 nm.

#### Scanning electron microscopy (SEM)

SEM images of thin films coated on SPR sensors were captured using an Apreo Field Emission scanning electron microscope (Thermo Fisher Scientific, USA). The substrates were coated with a 3 nm gold layer using a 208 HR B sputter coater (Cressington, UK). The sensors were mounted on copper tape, and images were captured in immersion mode with T2 detection at 6500–25000× magnification.

#### Protein production and purification

Wild-type FsC and the inactive S120A mutant were produced in recombinant *E. coli* BL21 (DE3) cells (New England Biolabs, catalog number: 2566) harboring the pFCEX1D plasmid as described previously [4]. In short, the cells were grown in 500 mL 2×LB medium and induced with isopropyl-$\beta$-D-thiogalactopyranoside (IPTG) at $OD_{600} \sim 1.8$, followed by incubation at 25°C, 225 rpm, overnight. The cells were harvested by centrifugation, and periplasmic extracts were obtained by resuspending the pellet in 50 mL 100 mM Tris HCl (pH 7.5) supplemented with 500 mM sucrose, 0.5 mM EDTA, and a cOmplete ULTRA protease inhibitor tablet (Roche), followed by 50 mL ultrapure water. The supernatant was purified on an ÄKTA pure FPLC system (Cytiva) using a 5 mL HiTrap CM FF cation exchange column (Cytiva), applying a 0–0.5 M NaCl gradient in 20 mM sodium acetate (pH 5.0). Fractions containing the pure target enzyme were identified by SDS-PAGE, pooled, and concentrated using a VivaSpin 20 centrifugal concentrator (Sartorius) with a 10 kDa molecular weight cut-off.

Cellulase and purified FsC samples were buffer-exchanged into 25 mM sodium phosphate (pH 6.5) supplemented with 10 mM NaCl by gel filtration using a PD MidiTrap G-25 column (Cytiva). Enzyme concentrations were determined by measuring on a NanoDrop ND-1000 spectrophotometer (Thermo Fisher Scientific), using the theoretical extinction coefficients $\varepsilon = 68995\ \mathrm{M}^{-1}\ \mathrm{cm}^{-1}$ for cellulase, and $\varepsilon = 14690\ \mathrm{M}^{-1}\ \mathrm{cm}^{-1}$ for FsC, calculated using the ProtParam tool [5].

#### Spectrophotometric pull-down assays

Binding of FsC-S120A to PET and cellulose powder was measured using a Micro BCA protein assay kit (Thermo Scientific, catalog number: 23235), following their standard protocol. In short, a dilution series of FsC-S120A at concentrations of 0, 0.05, 0.1, 0.2, 0.3, 0.6, 1.0, and 2.0 μM was prepared in 25 mM sodium phosphate supplemented with 10 mM NaCl (pH 6.5). 10 mg PET or cellulose powder was added to 200 μL protein samples. The samples were incubated at 40°C for 1 h at 300 rpm. The samples were centrifuged to pellet the substrates, and 150 μL of the supernatant was transferred to a 96-well plate (Corning). 150 μL BCA working reagent was added to each well prior to incubation at 37°C for 2 h at 300 rpm. The samples were cooled to room temperature and absorbance at 562 nm was measured using an Infinite 200 PRO plate reader (TECAN, Switzerland). The concentration of free protein $[\mathrm{P}_{\mathrm{free}}]$ was determined using a standard curve of FsC-S120A from samples treated in the same way as the assay samples. The concentration of bound protein $[\mathrm{P}_{\mathrm{bound}}]$ was calculated by subtracting the measured free protein concentration from the total protein concentration. Binding parameters were estimated by fitting the experimental data to a Langmuir isotherm $\mathrm{P}_{\mathrm{bound}} = B_{\mathrm{max}}[\mathrm{P}_{\mathrm{free}}]/(K_d + [\mathrm{P}_{\mathrm{free}}])$.

#### Surface plasmon resonance (SPR) spectroscopy

SPR measurements were performed on an MP-SPR Navi 210A VASA instrument (BioNavis, Finland), at 40°C and 785 nm, using an angular scan range of 42–77.9°. For swelling, binding, and degradation experiments, 25 mM sodium phosphate (pH 6.5) supplemented with 10 mM NaCl (degassed by He sparging) was used as the buffer. SPR sensors coated with substrate thin films were equilibrated in buffer until a stable baseline was obtained (30 min for PET, >24 h for cellulose). Binding of FsC-S120A on PET, cellulose, cellulose-PET, and PDADMAC substrates was measured at a flow rate of 25 μL $\mathrm{min}^{-1}$, with an injection time of 8 min, after which the sensor was rinsed with buffer until a stable baseline was achieved. Enzymatic degradation of PET, cellulose, and cellulose-PET films was measured at a flow rate of 10 μL $\mathrm{min}^{-1}$, with an injection time of 10 min, followed by rinsing with buffer.

#### Thickness determination from SPR

To calculate film thickness based on SPR response, we produced a calibration curve showing SPR response as a function of refractive index (RI), as shown by Csarman *et al.* [6]. A dilution series of glycerol in pure water with concentrations of 0, 1.25, 5, 10, and 15% (w/w) was prepared, and the RI of each solution was measured using a 0–50% sugar refractometer (Bellingham & Stanley Ltd) at 23°C. The solutions were injected onto a clean gold SPR sensor, with a flow rate of 200 μL $\mathrm{min}^{-1}$, at 23°C, rinsing with pure water in between injections. The SPR response for each concentration was measured in triplicate. The SPR sensitivity factor $m$ was determined as the slope of the regression line. Film thickness was determined using equation S-1 [7].

$$d = \frac{l_d}{2} \frac{\Delta\theta}{m(\eta_a - \eta_s)} \tag{S-1}$$

Here, $d$ is the thickness of the thin film, $l_d$ is the characteristic decay length of the evanescent wave (set to $0.37\lambda$ [6, 7], where $\lambda$ is the wavelength of the incident light), $\Delta\theta$ is the difference in SPR resonance angle measured for the film-coated sensor and a clean gold sensor, $m$ is the sensitivity factor determined from the calibration curve, $\eta_a$ is the RI of the adsorbed layer, and $\eta_s$ is the RI of the buffer solution (measured to 1.334 at 40°C). We used RI values of 1.47 for PDADMAC [8], 1.56 for PET [9] and 1.47 for cellulose [10]. Because the RI values have a much higher impact than the SPR response on the calculated thickness $d$ in Eq. S-1, we added an error interval of $\pm$ 0.02 for the RIs, which covers the range of previously reported values [8–11]. We assumed that the RI of the mixed cellulose-PET film would lie between the RIs of pure PET and cellulose, i.e., 1.47–1.56.

#### Fitting of kinetic adsorption models

Prior to fitting, the sensorgrams were baseline-corrected and normalized to the maximum SPR response. Four kinetic models were fit to the experimental data, M1 (fully reversible), M2 (reversible with a transition to irreversible), M3 (parallel reversible and irreversible), and M4 (fully irreversible), as shown below, where E is the free enzyme, S is the substrate, ES is the bound enzyme, and the subscript $i$ denotes irreversible binding.

$$
\begin{aligned}
\text{M1:} \quad & \mathrm{E + S} \underset{k_{-1}}{\overset{k_1}{\rightleftharpoons}} \mathrm{ES} \\
\text{M2:} \quad & \mathrm{E + S} \underset{k_{-1}}{\overset{k_1}{\rightleftharpoons}} \mathrm{ES} \xrightarrow{k_i} \mathrm{ES}_i \\
\text{M3:} \quad & \mathrm{E + S} \underset{k_{-1}}{\overset{k_1}{\rightleftharpoons}} \mathrm{ES}, \quad \mathrm{E + S} \xrightarrow{k_i} \mathrm{ES}_i \\
\text{M4:} \quad & \mathrm{E + S} \xrightarrow{k_1} \mathrm{ES}_i
\end{aligned}
$$

The models were fit to the normalized experimental data by numerical integration of the corresponding ODEs using `scipy.integrate.odeint` and bounded nonlinear least-squares optimization using `scipy.optimize.curve_fit`. Adsorption and wash-off were fitted simultaneously using a single set of parameters, with the bulk enzyme concentration set to zero upon transition to the wash-off phase. Fitting was performed over a grid of initial parameter estimates and bounds, and the parameter set yielding the lowest mean squared error (MSE) was selected. Parameter errors were estimated from the diagonal elements of the covariance matrix. Surface occupancy ($\Gamma_T$), i.e., total bound enzyme, was described by the sum of the reversibly ($\Gamma_E$) and irreversibly ($\Gamma_I$) bound enzyme populations, with adsorption limited by the available surface capacity ($\Gamma_0 = \Gamma_{\text{max}} - \Gamma_E - \Gamma_I$).

#### Binding site density from SPR response

The SPR response is proportional to the adsorbed mass per area. Thus, the maximum SPR response at saturation ($R_{\text{max}}^{\text{S}}$) is proportional to the binding site density ($\rho$) on the sensor surface, which represents the number of binding sites per area. For SPR measurements of FsC-S120A binding to PET ($i = \text{P}$), cellulose ($i = \text{C}$) and a mixed cellulose-PET ($i = \text{PC}$) film, $\rho_i = aR_{\text{max},i}^{\text{S}}$, where $a$ is a constant common for all substrates, and $R_{\text{max}}^{\text{S}}$ is the maximum SPR response at saturation. If complete saturation is not achieved during injection, the experimental maximum SPR response ($R_{\text{max}}$) underestimates the available binding sites. This is a fairly common issue in SPR experiments on low-affinity interactions, where injection volume limitations and the need for sufficiently high flow rates limit the available injection time. Thus, we incorporated the maximum surface coverage from the M2 fit to estimate the SPR response at saturation as $R_{\text{max}}^{\text{S}} = R_{\text{max}}\Gamma_{\text{max}}$, where $R_{\text{max}}$ is the experimental maximum SPR response in RU at the highest concentration injected (5 μM). This gives the following relationship between the cellulose and PET binding site densities:

$$
\frac{\rho_{\text{P}}}{\rho_{\text{C}}} = \frac{R_{\text{max,P}}^{\text{S}}}{R_{\text{max,C}}^{\text{S}}}. \tag{S-2}
$$

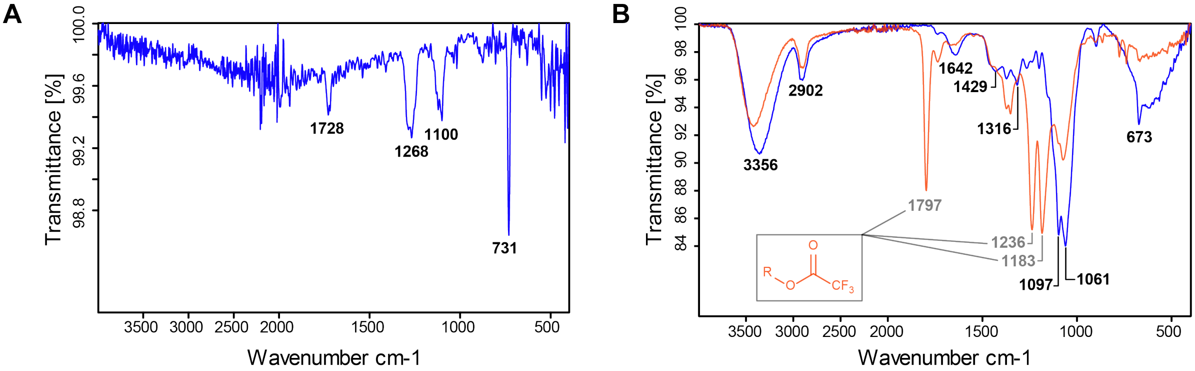


**FIGURE S1** | FT-IR transmission spectra of thin films of PET (A) and cellulose (B) coated on SPR sensors. (A) PET absorption bands were observed at 1728 $cm^{-1}$ (C=O stretching), 1268 $cm^{-1}$ (ester stretching), 1100 $cm^{-1}$ ($CH_2$), and 731 $cm^{-1}$ (benzene ring) [12]. (B) Cellulose FT-IR spectra were recorded shortly after film preparation (red) and after 2 days of exposure to ambient air (blue). Absorption bands belonging to trifluoroacetyl groups (1797, 1236, and 1183 $cm^{-1}$) disappeared after 2 days in ambient air. Cellulose absorption bands were observed at 3356 $cm^{-1}$ (OH stretching), 2902 $cm^{-1}$ (CH stretching), 1642 $cm^{-1}$ ($H_2O$ bending from absorbed water), 900–1100 $cm^{-1}$ (CO and CC stretching), and 673 $cm^{-1}$ (C–OH bending) [13].

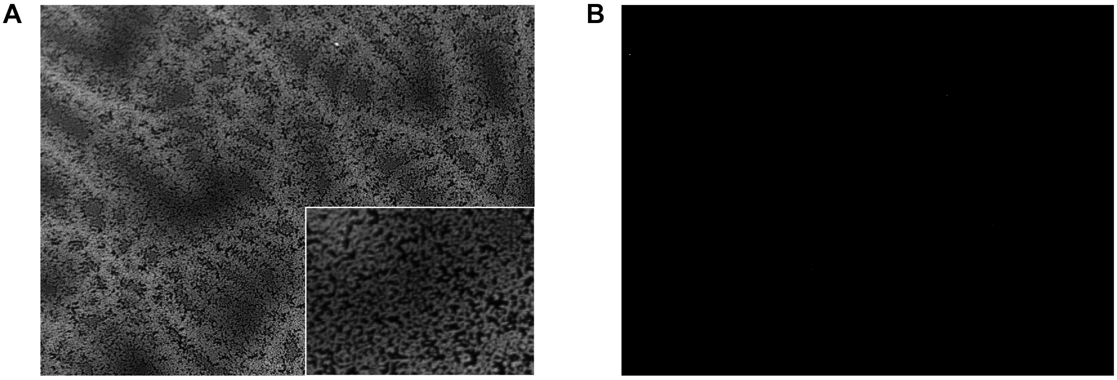



**FIGURE S2** | Fluorescence microscopy images of cellulose-PET film (A) and PET film (B) stained with calcofluor white. Calcofluor white selectively stains cellulose (white areas).

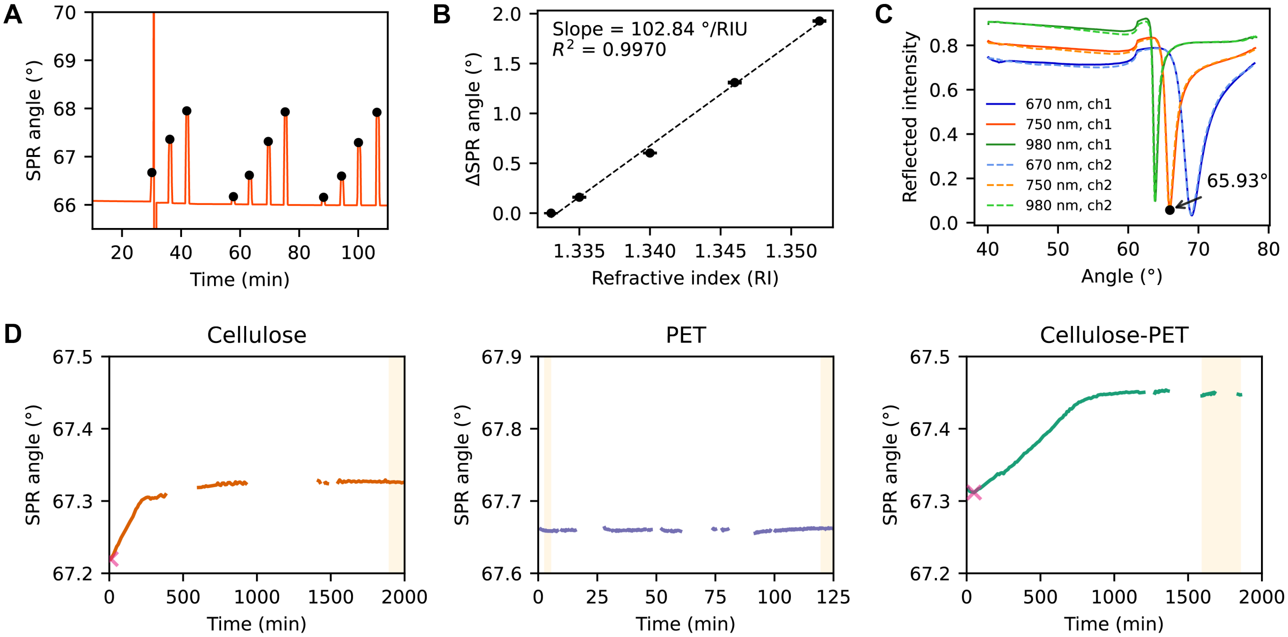


**FIGURE S3** | Film thickness and swelling from SPR response. (A) SPR sensorgram (785 nm) from injection of glycerol solutions (concentrations 0%, 1.25%, 5.03%, 10.0%, and 15.1% (w/w)). Points used to generate the calibration curve are marked as black dots. (B) Calibration curve (785 nm) fitted to SPR response (deviation from baseline) of glycerol solutions as a function of refractive index (RI). (C) SPR curves of a pure gold sensor in 25 mM sodium phosphate (pH 6.5) containing 10 mM NaCl. The reference SPR angle for thickness determination is marked with an arrow. (D) SPR sensorgrams (785 nm) showing swelling of cellulose, PET, and cellulose-PET thin films over time during incubation in buffer. Missing data points are due to air bubble formation where reliable SPR angles could not be obtained. These curves were used to calculate film thickness. For cellulose-containing films, the minimum SPR response was used to determine initial thickness (pink cross). Initial PET film thickness and thickness after swelling for all films were determined from the average SPR response in the orange shaded areas shown on the graph.

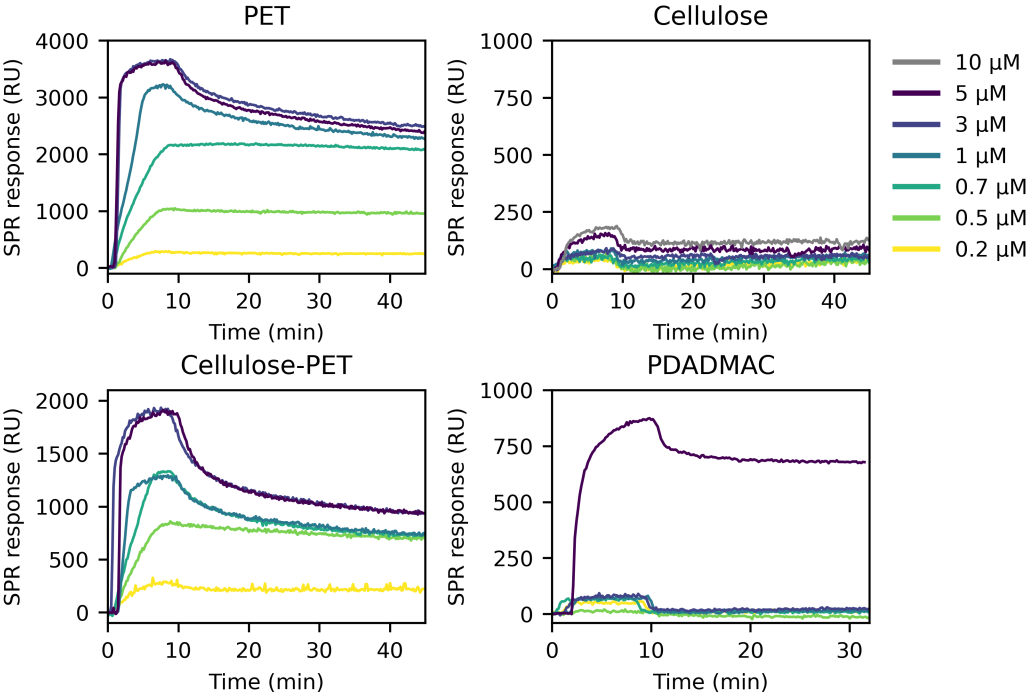


**FIGURE S4** | SPR sensorgrams showing association and dissociation of FsC-S120A (0.2–5 μM) on PET, cellulose, and cellulose-PET thin films, and a PDADMAC-coated gold sensor. On cellulose, an additional 10 μM concentration is included to show that 5 μM gives sufficient saturation. The flow rate was 25 μL/min, and the enzyme injections lasted 480 seconds. The sensorgrams are given for a wavelength of 785 nm. Note the difference in the axes. Each substrate and concentration was measured once on a single sensor; the error bars in the main-text figures therefore reflect the standard deviation of the baseline resonance angles for each injection.

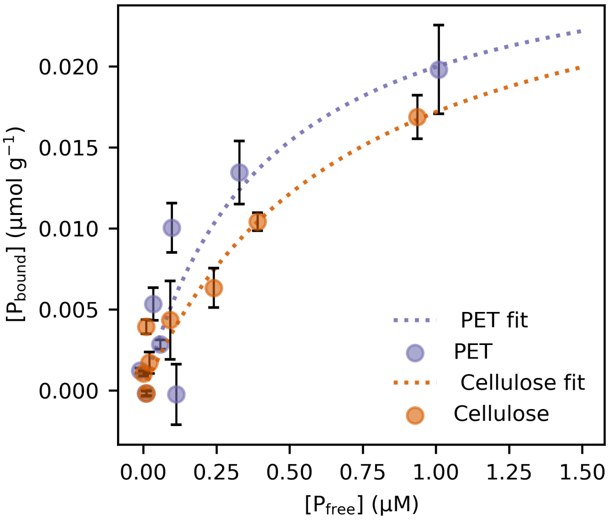


**FIGURE S5** | Langmuir adsorption isotherms from BCA pull-down assay of FsC-S120A on PET and cellulose powder in 25 mM sodium phosphate, 10 mM NaCl (pH 6.5). The error bars represent the standard deviation from three replicates. Binding parameters were estimated to $K_d = 0.4 \pm 0.3$ µM, $B_{\max} = 0.03 \pm 0.01$ µmol/g on PET and $K_d = 0.7 \pm 0.4$ µM, $B_{\max} = 0.03 \pm 0.01$ µmol/g on cellulose.

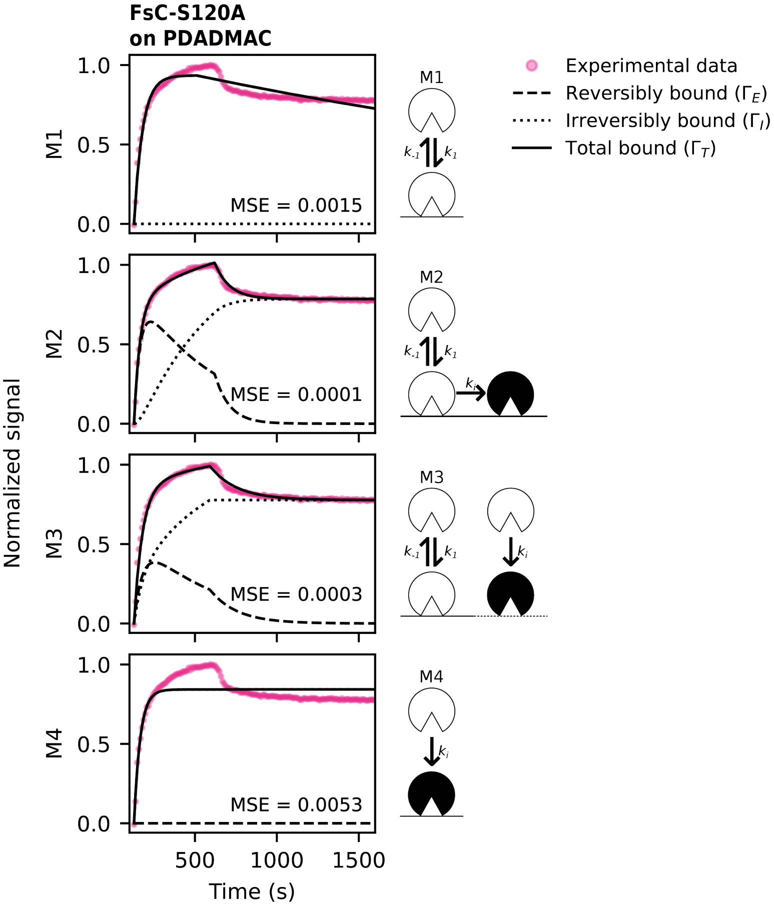


**FIGURE S6** | Kinetic models fit to SPR sensorgrams (pink dots) for FsC-S120A (5 μM) binding to PDADMAC. The models (illustrated on the right) include fully reversible binding (M1; first row), reversible binding with a transition to irreversible (M2; second row), parallel reversible and irreversible binding (M3; third row), and fully irreversible binding (M4; fourth row). White circles indicate free and reversibly bound protein, and black circles indicate irreversibly bound protein. The symbols indicate the rate constants for association ($k_1$), dissociation ($k_{-1}$) and transition to the irreversibly bound state ($k_i$). The fits for the reversibly bound (dashed line), irreversibly bound (dotted line), and total bound enzyme (solid line) are shown. The fitted kinetic parameters were, from M2: $k_1 = 3707 \pm 37$ $M^{-1}$ $s^{-1}$, $k_{-1} = (7.5 \pm 0.3) \times 10^{-3}$ $s^{-1}$, $k_i = (3.00 \pm 0.03) \times 10^{-3}$ $s^{-1}$, $\Gamma_{\max} = 1.16 \pm 0.01$, and $K_d = 2.03 \pm 0.07$ μM, and from M3: $k_1 = 1957 \pm 64$ $M^{-1}$ $s^{-1}$, $k_{-1} = (5.6 \pm 0.4) \times 10^{-3}$ $s^{-1}$, $k_i = 1700 \pm 71$ $M^{-1}$ $s^{-1}$, $\Gamma_{\max} = 1.05 \pm 0.01$, and $K_d = 2.9 \pm 0.2$ μM.

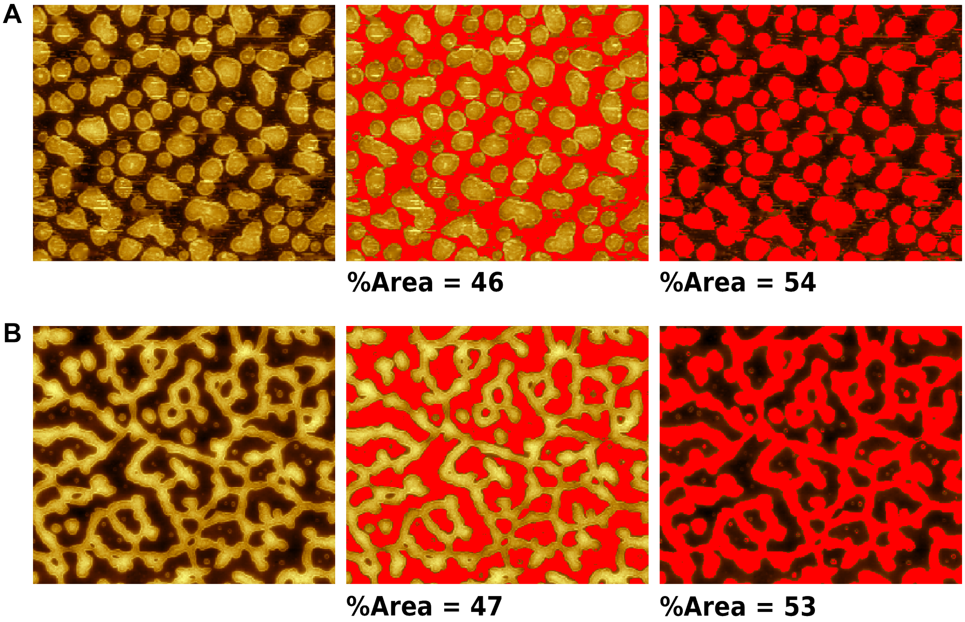


**FIGURE S7** | Estimation of surface area fractions in PET-cellulose thin film, from AFM images of two areas of the same film (A, B). The areas (red) were extracted using ImageJ [14], by applying a color threshold distinguishing each phase.

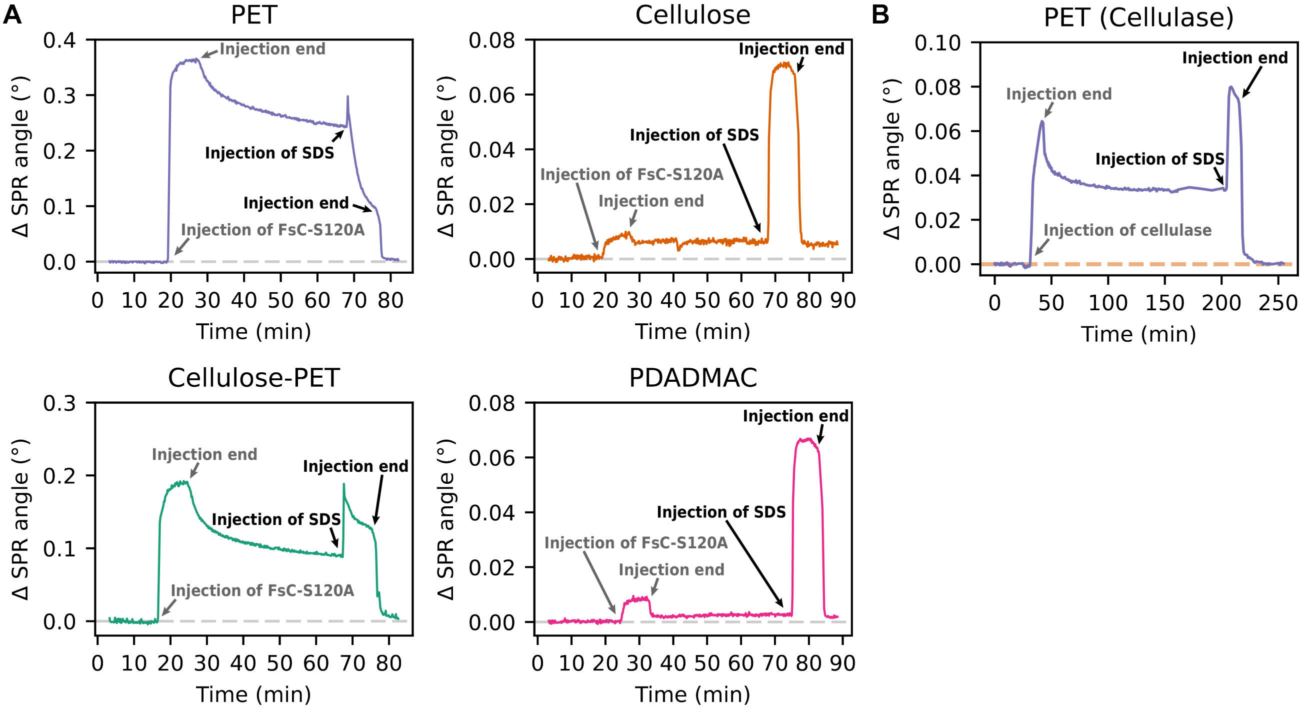


**FIGURE S8** | SPR sensorgrams (785 nm) showing regeneration of coated SPR sensors, removing irreversibly bound protein after injection of 1 mM sodium dodecyl sulfate (SDS). (A) FsC-S120A (3 μM) on PET, cellulose, cellulose-PET, and PDADMAC, injected at a flow rate of 25 μL/min. (B) Cellulase (15 μM) on PET, injected at a flow rate of 10 μL/min. Injection start and end points are indicated with arrows. Note the differences in the y-axis scale.

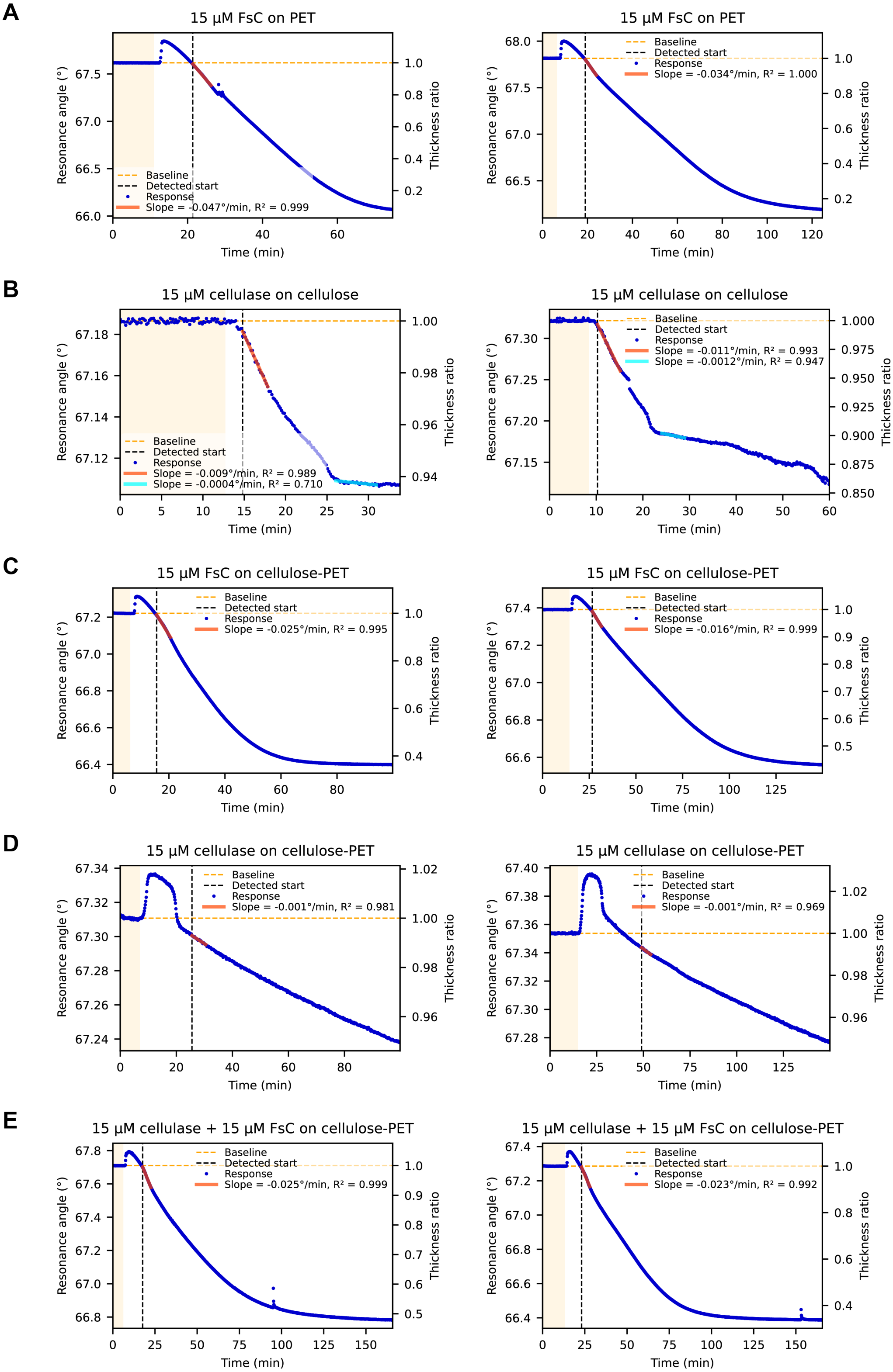


**FIGURE S9** | SPR sensorgrams (785 nm) showing enzymatic degradation of thin films. Two replicates of each experiment are shown: (A) FsC on PET, (B) cellulase on cellulose, (C) FsC on cellulose-PET, (D) cellulase on cellulose-PET, and (E) equimolar mixture of FsC and cellulase on cellulose-PET. 15 μM enzyme was injected at a flow rate of 10 μL/min for 10 min, before rinsing with buffer. Degradation rates were determined as the slope of a regression line (red line) fitted to a 5-minute region of the measured SPR angle (blue dots) after binding equilibrium had been established. We defined the start of this region as the point (black line) where the SPR response dropped below the initial baseline (orange line). The right-hand axis shows the change in film thickness relative to the initial film thickness, assuming the RI of the material does not change during the experiment.

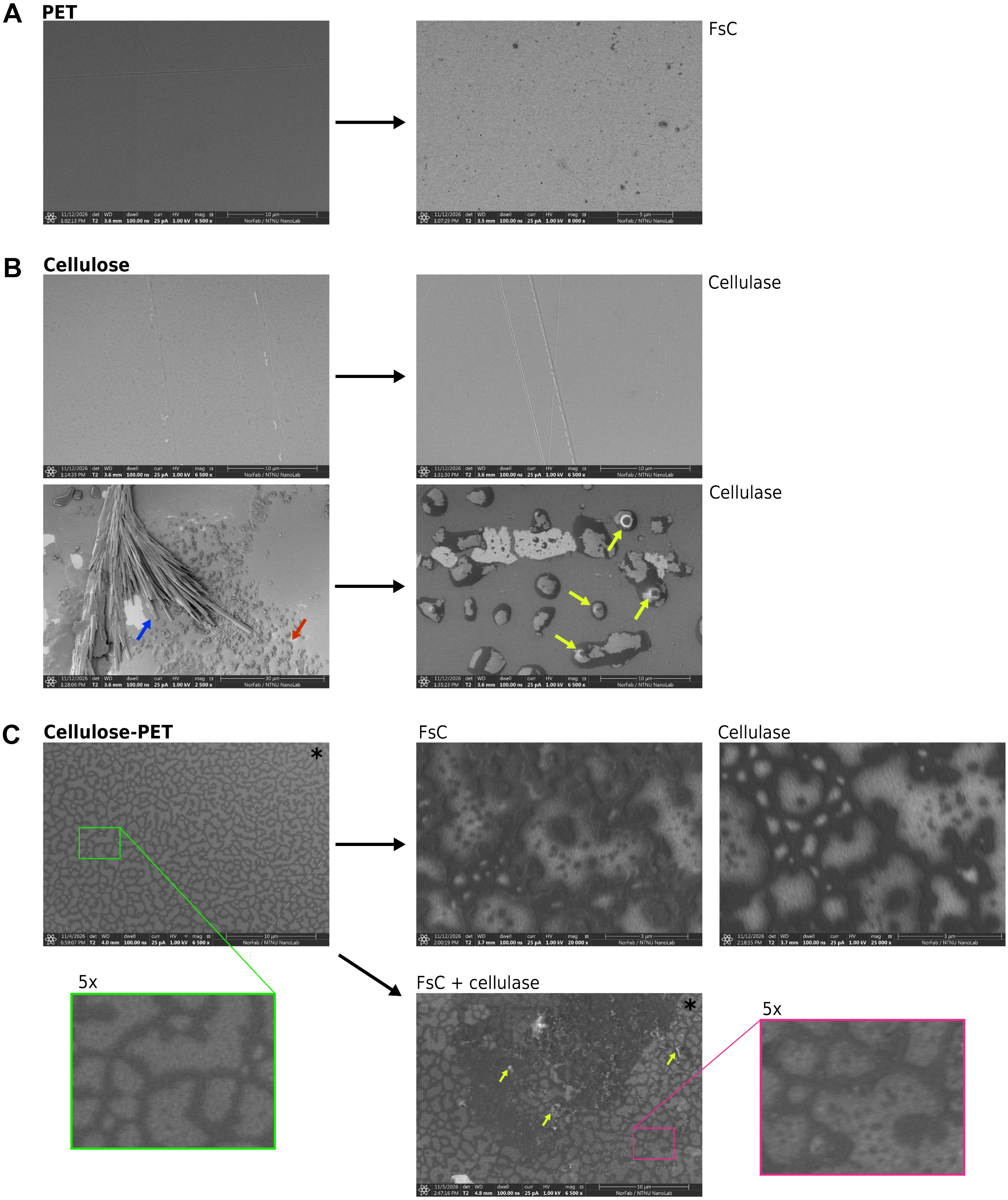


**FIGURE S10** | SEM images of thin films coated on SPR sensors. For each film, images were captured from both untreated regions (left panel) and regions within the SPR flow cell treated with FsC and cellulase (right panel), as indicated on each image. (A) PET film treated with FsC. (B) Cellulose film treated with cellulase. Two images are shown to illustrate the variation in surface topography. The heterogeneous parts of the film (lower image), showed cellulose fibers (blue arrow) and particles (red arrow). Examples of exposed cellulose crystals in the cellulase-treated film are indicated with yellow arrows. (C) Cellulose-PET film treated with FsC, cellulase and a mixture of FsC and cellulase. Yellow arrows show examples of crystal-like features. Inserts outlined in green (untreated) and pink (treated with FsC and cellulase) show 5-fold amplified images of the regions within the boxes. Images marked with an asterisk (*) are captured from films that were not sputter-coated with a gold layer.

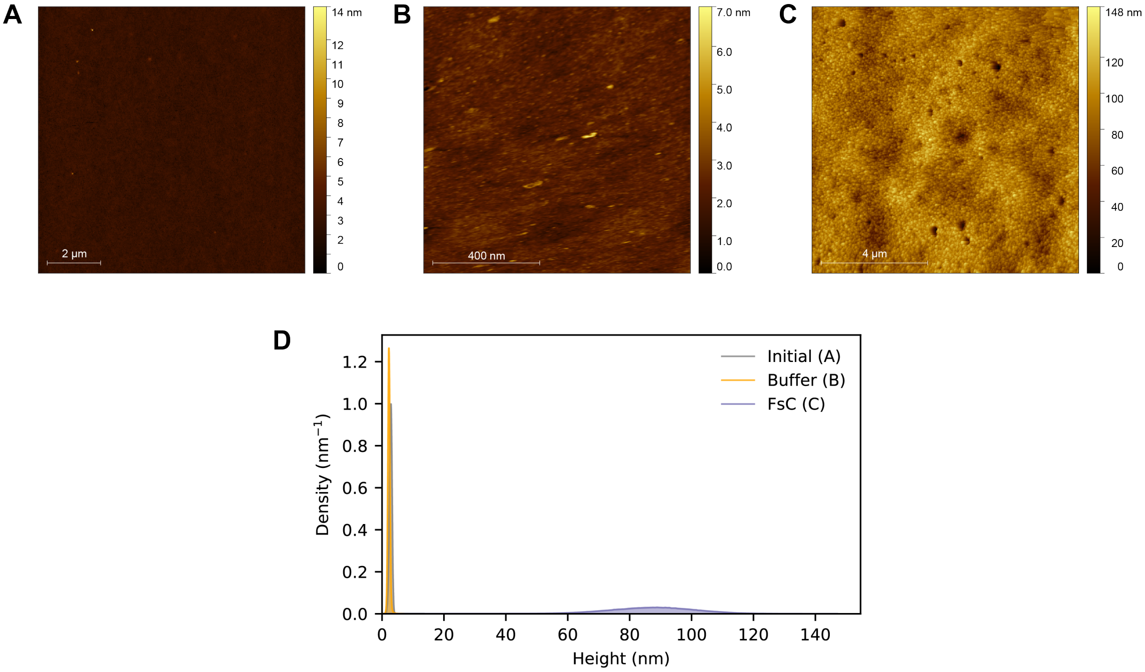


**FIGURE S11** | AFM images of PET film, non-treated (A), treated with buffer (B), and treated with FsC (C). RMS roughness was 0.4 nm (A), 0.4 nm (B), and 13.8 nm (C). Height distribution profiles (D) reflect the increased roughness upon FsC treatment. The film was prepared by spin-coating (8000 rpm, 90s, 1200 rpm $s^{-1}$) a Si wafer with a solution of 12% PET in 60% TFA and 40% dichloromethane. The film was treated with 100 µL 30 µM FsC in 50 mM Tris-HCl (pH 7.5) for 16 h. After incubation, the film was washed with ultrapure water and dried under a stream of nitrogen. Note that this film was prepared and enzyme-treated with a different protocol from that used for the SPR sensor films.

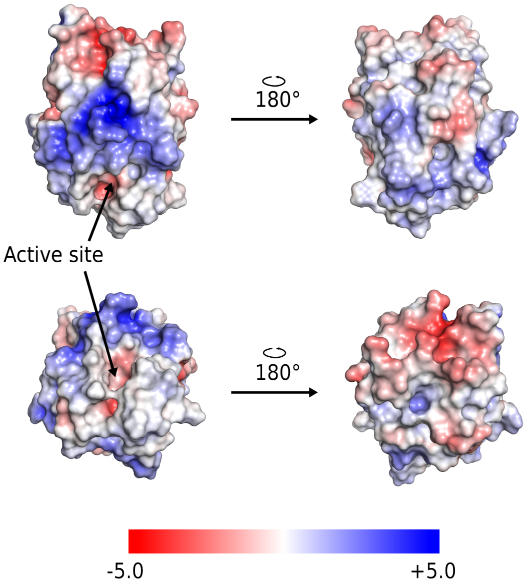


**FIGURE S12** | Electrostatic potential surface of FsC (from the crystal structure, PDB ID: 1CEX [15]), created using the APBS plugin in PyMOL [16].
